# Transgenic neutralization of oxidized phospholipids limits bleomycin-induced lung injury and fibrotic remodeling in mice

**DOI:** 10.64898/2026.12.16.774701

**Authors:** Wenxi Tang, Bingpeng Yao, Jason L. Guo, Xiaoli Sun, Ruijie Feng, Moyu Lyu, Brendan Lee, Srinivasa T. Reddy, Dawoud Sulaiman, Arnab Chattopadhyay, Michael T. Longaker, Elizabeth J. Tarling, Xin Sun, Christopher K. Glass, Joseph L. Witztum, Eniko Sajti

**Author notes:** Corresponding author: Eniko Sajti,. Deceased August 2026 (Joseph L. Witztum).

## Abstract

Oxidized phospholipids (OxPL) are generated during oxidative tissue injury and can amplify innate immune responses, but their contribution to fibrotic lung remodeling remains incompletely defined. We tested whether endogenously generated OxPL are required for the development of bleomycin-induced lung injury and fibrosis. Male wild-type mice and transgenic mice constitutively expressing the E06 single-chain variable fragment (E06-scFv), which binds phosphocholine-containing oxidation-specific epitopes, received a single intratracheal dose of bleomycin or saline and were followed for up to 21 days. E06-scFv-expressing mice had improved survival and less weight loss after bleomycin. They also had lower lung hydroxyproline content, lower histopathologic fibrosis scores and reduced collagen-positive area, and preserved extracellular matrix architecture quantified by unbiased morphometric analysis. Inspiratory capacity and respiratory system compliance were higher in E06-scFv-expressing mice after bleomycin, whereas airway responsiveness was unchanged. Protection was accompanied by fewer lipid-laden bronchoalveolar lavage macrophages and reduced recruitment of macrophages or monocytes and lymphocytes. Thus, endogenous E06-scFv-recognized oxidized phospholipids are required for the full severity of bleomycin-induced lung injury, contributing to its macrophage, inflammatory, structural, and physiological components alike. Neutralizing these oxidation-specific epitopes preserves lung architecture and function, identifying them as a candidate target in oxidative lung injury and fibrosis.

## Introduction

Pulmonary fibrosis develops when tissue injury fails to resolve and is replaced by persistent inflammation, fibroblast activation, and extracellular matrix remodeling [1–4]. Oxidative stress is a prominent feature of human fibrotic lung disease and experimental lung injury [5, 6]. Reactive oxygen species generated during injury damage DNA, proteins, and membrane lipids, yet the oxidized molecules that propagate tissue injury after the initiating insult remain incompletely defined. Bleomycin (BLM), which forms redox-active metal complexes that generate reactive oxygen species and induce DNA strand breaks and epithelial injury, produces a well-characterized sequence of acute lung injury followed by inflammatory and fibrotic remodeling [7–9]. Increased lipid peroxidation has also been documented in human interstitial lung disease [10, 11], raising the possibility that oxidized membrane lipids actively participate in disease propagation rather than serving only as markers of oxidative stress.

Oxidized phospholipids (OxPL) comprise a structurally and functionally heterogeneous family of bioactive lipids generated when phospholipids containing polyunsaturated fatty acids undergo oxidation. Oxidation can produce fragmented and full-length species with distinct biological activities, and the effects of OxPL vary with molecular structure, concentration, cellular compartment, and the receptors and metabolic pathways present within a tissue niche [12]. Phosphocholine-containing oxidation-specific epitopes are displayed on oxidized lipoproteins, apoptotic cells, and injured tissues and can engage scavenger and pattern-recognition pathways, including CD36, SR-BI, TLR2, and TLR4 [12–16]. In the lung, OxPL have been implicated in several forms of injury. OxPL accumulate during acute lung injury and can amplify TLR4-dependent inflammatory responses [16]; the host lipase AOAH deacylates inflammatory OxPL and limits experimental acute lung injury [17]; and neutralization of oxidized phosphatidylcholine reduces airway inflammation and hyperresponsiveness in experimental allergic asthma [18]. More recently, E06-scFv mice were protected from inflammatory lung injury induced by repetitive poly(I:C), and OxPL were increased in BAL from patients with severe COVID-19, further supporting a role for endogenous OxPL as amplifiers of pulmonary immunopathology [19]. These observations establish the biological relevance of OxPL in lung disease but also emphasize that their effects are context dependent and that the cellular pathways linking endogenous OxPL to tissue remodeling remain incompletely defined.

Macrophages are central regulators of the fibrotic response to BLM injury. Lineage-tracing studies demonstrated that recruited monocytes give rise to monocyte-derived alveolar macrophages that acquire profibrotic transcriptional programs and are required for full development of BLM-induced fibrosis, whereas depletion of tissue-resident alveolar macrophages does not confer similar protection [20]. Single-cell studies subsequently identified transitional and monocyte-derived macrophage states within fibrotic niches in mouse and human lungs [21, 22]. Lipid handling is an important component of this biology. Direct administration of the oxidized phosphatidylcholine species POVPC promotes macrophage lipid accumulation, TGF-beta production, and pulmonary fibrosis in a CD36-dependent manner [23], whereas CD36 deficiency reduces fibrosis after BLM despite the receptor’s broad ligand repertoire and additional functions [24]. Consistent with a role for OxPL metabolism, loss of lysosomal phospholipase A2 increases macrophage lipid accumulation and worsens BLM fibrosis, whereas enhancing LPLA2 activity attenuates these responses [25]. Thus, existing studies strongly implicate oxidized lipid handling in macrophage-dependent fibrosis, but they do not establish whether direct neutralization of endogenously generated OxPL is sufficient to interrupt the integrated inflammatory, structural, and physiological response to BLM.

Here we tested whether endogenously generated, E06-scFv-recognized OxPL are required for the full severity of BLM-induced lung injury and fibrosis. We compared wild-type mice with transgenic mice that constitutively secrete the E06 single-chain variable fragment, assessing survival, body weight, lung collagen content and histopathology, extracellular matrix architecture, pulmonary mechanics, airspace inflammation, and macrophage lipid accumulation after a single intratracheal dose of BLM. Because the transgene is expressed constitutively, this design asks whether the target is required for disease severity, not whether neutralization initiated after injury can modify established disease.

## Materials and Methods

### Sex as a biological variable

Male C57BL/6J mice (wild-type [WT]) and E06-scFv transgenic mice (E06-Tg) were used for the experiments presented in this study. Male C57BL/6 mice were chosen because they develop more severe and consistent BLM-induced lung inflammation and fibrosis than females, an effect attributable in part to androgen signaling, paralleling the higher prevalence and severity of idiopathic pulmonary fibrosis in men [26, 27]. Because the fibrotic and inflammatory response to BLM is sexually dimorphic, whether OxPL neutralization confers similar protection against fibrosis in female mice remains to be determined.

### Animals

C57BL/6J mice (wild-type [WT]) were originally purchased from Jackson Laboratory (Bar Harbor, ME) and bred and maintained in our vivarium. E06-scFv transgenic (E06-Tg) mice on the C57BL/6J background were generated in our laboratory and have been extensively characterized elsewhere. E06-Tg mice are hemizygous for the E06-scFv transgene and carry approximately 60 transgene copies. Hemizygous mice yield plasma E06-scFv concentrations of approximately 10-20 μg/mL [14, 28]. Experimental WT and E06-Tg mice were obtained using two breeding strategies: transgene-negative and transgene-positive littermates generated from E06-Tg × WT crosses, and mice obtained from separately maintained WT and E06-Tg breeding lines on the C57BL/6J background. All mice were bred and maintained in the pathogen-free animal facility at the University of California, San Diego (UCSD) and were used in accordance with the Guide for the Care and Use of Laboratory Animals of the NIH. Mice were housed in a temperature-controlled environment (22°C) on a 12-hour light/12-hour dark cycle with free access to food and water. All animals were in good health prior to experimentation.

### Bleomycin-induced lung injury and fibrosis

WT and E06-Tg mice (10–12 weeks of age) were anesthetized with a ketamine/xylazine cocktail (ketamine 100 mg/kg, Zoetis, Parsippany, NJ; xylazine 10 mg/kg, VetOne, Boise, ID) and administered bleomycin sulfate (BLM; Sigma-Aldrich, St. Louis, MO, catalog number B8416-15UN, lot numbers SLCB439 and SLCQ2075, used across independent experimental groups) intratracheally at 1.5 U/kg body weight dissolved in sterile saline, or an equivalent volume of sterile saline as a control.

Mice had free access to food and water, and their health and clinical condition were monitored daily throughout the experimental period. Baseline body weight was measured immediately before BLM or saline administration, and subsequent body-weight measurements were performed on days 4, 7, 10, 14, 17, and 21, depending on the scheduled experimental endpoint of each cohort. A body-weight loss of 20% or more relative to baseline was defined as the humane endpoint for euthanasia. Animals meeting this predefined humane endpoint were euthanized immediately upon identification during scheduled body-weight assessments. Assessment of humane endpoint criteria was performed by investigators blinded to genotype. Research personnel conducting animal experiments received training in rodent handling and restraint, anesthesia, euthanasia, specialized experimental procedures, and animal welfare monitoring.

A total of 126 mice were included in the survival analysis, comprising 26 WT saline, 23 E06-Tg saline, 37 WT BLM, and 40 E06-Tg BLM mice. Of these, 15 animals were euthanized upon meeting humane endpoint criteria (12 WT BLM and 3 E06-Tg BLM), 3 animals died spontaneously between observations (2 WT BLM and 1 E06-Tg BLM), and 108 animals survived to their scheduled experimental endpoints. Both humane endpoint euthanasia and spontaneous deaths were recorded as death events in the survival analysis. Animals surviving to their scheduled experimental endpoints were censored at the time of scheduled euthanasia.

Individual cohorts were followed for 7, 10, 14, or 21 days after treatment. All animals undergoing euthanasia, either upon reaching the predefined humane endpoint or at scheduled experimental endpoints, were euthanized by CO₂ inhalation followed by induction of pneumothorax as a secondary method to ensure death. At the scheduled experimental endpoints, blood, bronchoalveolar lavage fluid, and lung tissue were collected as described below.

### flexiVent protocol for pulmonary functional assessment

Mice were anesthetized with ketamine/xylazine as described above and additionally administered acepromazine (1 mg/kg; VetOne, Boise, ID) intraperitoneally. Mice were tracheotomized with a 20-gauge catheter connected to a flexiVent ventilator (SCIREQ, Montreal, Canada) and ventilated at a tidal volume of 9 mL/kg at 150 breaths/min, with positive end-expiratory pressure set at 3 cmH2O. Following two recruitment maneuvers, inspiratory capacity was measured by a deep-inflation maneuver to 30 cmH2O and static compliance (Cst) was derived from a stepwise pressure-volume maneuver, both acquired before methacholine challenge. For methacholine challenge, a connected nebulizer delivered serial doses of methacholine (0, 6, 12, and 24 mg/mL in saline) for 10 seconds each. Respiratory system resistance (Rrs) and elastance (Ers) were measured at each methacholine dose using the single-frequency forced-oscillation (snapshot) perturbation.

### Bronchoalveolar lavage (BAL) fluid collection

A 22-gauge catheter (Exel International, Saint-Laurent, Quebec, Canada) was inserted into the trachea of terminally euthanized mice, and 1.5 mL sterile saline was instilled into the lung and withdrawn by gentle retraction after 30 seconds. Total BAL cell counts were determined by mixing BAL fluid with Trypan Blue (1:1) and counting with a hemacytometer under light microscopy. Cell pellets were used for cytospin preparation or RNA extraction using TRIzol LS (Thermo Fisher Scientific, Waltham, MA).

### Cytospin

BAL cell pellets were resuspended in 750 μL PBS (sufficient for 3 cytospin slides), and 250 μL of cell suspension was added to each cytology funnel. Samples were centrifuged at 1,500 rpm for 5 minutes to adhere cells to microscope slides. Slides were fixed in either 4% paraformaldehyde (10 minutes) or methanol (5 minutes).

### H&E staining for BAL cytospin slides

Methanol-fixed BAL cytospin slides were washed in tap water for 5 minutes, stained in hematoxylin solution (Electron Microscopy Sciences, Hatfield, PA) for 1 minute, and rinsed in distilled water for 3 minutes. Slides were counterstained with eosin working solution (Sigma-Aldrich) for 1 minute, dehydrated through 2 changes of 95% ethanol and 1 change of 100% ethanol, cleared in 2 changes of xylene (5 minutes each), and mounted with Cytoseal 60 (Thermo Fisher Scientific). Stained sections were imaged using a NanoZoomer slide scanner (UCSD Microscopy Core).

### Differential cell count of BAL cytospin

Scanned H&E-stained BAL cytospin slides were visualized with QuPath [29]. A 200 × 200-μm grid was applied to each image, and 5 random 2×2 grid regions per slide were selected for differential cell counting (macrophages/monocytes, lymphocytes, neutrophils, and eosinophils). Counts were normalized to total BAL cell count.

### Sirius Red staining

Collagen in whole lung sections was detected using Picrosirius Red/Fast Green (Rowley Biochemical, Danvers, MA). Paraffin-embedded slides were deparaffinized, rehydrated, washed under running tap water for 10 minutes, and rinsed in deionized water. Slides were treated with 0.2% phosphomolybdic acid (Sigma-Aldrich, HT-153) for 3 minutes, stained with Picrosirius Red/Fast Green solution (Rowley Biochemical, F-357-2, 42053 R-50) for 90 minutes, and rinsed in 0.01 N hydrochloric acid for 2 minutes. Slides were rinsed in 70% ethanol, dehydrated through 95% and 100% ethanol, and mounted with Cytoseal 60 (Thermo Fisher Scientific). Stained sections were imaged using a NanoZoomer slide scanner (UCSD Microscopy Core). Collagen-positive staining was quantified using Orbit Image Analysis [30].

### Ashcroft score with Sirius Red-stained slides

Pulmonary fibrosis severity was assessed using the Ashcroft scoring system as previously described [31]. Sirius Red-stained sections were evaluated by an investigator blinded to genotype and treatment group. For each sample, 5 non-overlapping fields were randomly selected per slide at identical magnification; fields containing predominantly bronchi or vessels were excluded. Fibrosis severity in each field was scored on a scale of 0 (normal lung architecture) to 8 (severe distortion of lung structure with extensive fibrotic consolidation), and scores from the 5 fields were averaged to generate a single mean Ashcroft score per animal.

### Oil Red O staining

Lipid-laden macrophages were identified by Oil Red O staining (Sigma-Aldrich). Oil Red O stock solution was prepared by dissolving 0.5 g Oil Red O in 100 mL isopropanol. BAL cytospin slides were fixed in 4% paraformaldehyde, washed briefly for 5 minutes, and rinsed with 60% isopropanol. Slides were stained with freshly prepared Oil Red O working solution (30 mL filtered stock solution plus 20 mL distilled water) for 15 minutes and rinsed with 60% isopropanol. Nuclei were counterstained with hematoxylin for 1 minute, and slides were rinsed in distilled water and mounted with Cytoseal 60 (Thermo Fisher Scientific).

### Lipid-laden macrophage index (LLMI)

Lipid accumulation in alveolar macrophages was assessed using Oil Red O-stained BAL cytospin preparations. The lipid-laden macrophage index (LLMI) was determined using a modified version of a previously described semiquantitative scoring method [32]. Briefly, alveolar macrophages were evaluated and individually assigned a score from 0 to 4 based on the proportion of cytoplasm occupied by Oil Red O-positive lipid droplets (0, no staining; 1, ≤25%; 2, 25–50%; 3, 50–75%; and 4, >75%). For samples containing fewer than 100 evaluable macrophages, the sum of individual scores was normalized to 100 cells. The resulting LLMI ranged from 0 to 400. All scoring was performed by an investigator blinded to genotype and treatment.

### Ultrastructural lung matrix analysis

Structural analysis of the lung interstitium was performed on Picrosirius Red-stained whole-lung sections, using a previously described matrix ultrastructural analysis pipeline [33, 34]. Whole-slide images were programmatically divided into 300 × 200-μm image tiles and processed by RGB normalization, color deconvolution, noise reduction, binarization, erosion filtering, and skeletonization. For each image tile, 147 local and global matrix features, including fiber diameter, length, branching, alignment, and tissue porosity, were quantified. The resulting high-dimensional feature set was reduced using UMAP for visualization. Pseudotime trajectory inference was performed using DDRTree in an unsupervised manner based solely on quantified image-level morphometric features, without incorporating genotype or treatment information. All experimental groups were fitted jointly. The trajectory root was assigned to the terminus corresponding to healthy-appearing tissue architecture, and pseudotime was calculated based on geodesic distance from this root along the inferred trajectory. Tile-level pseudotime values were averaged at the slide level to generate an animal-level measure of extracellular matrix architecture for biological comparison. A total of 7,163 image tiles contributed to the analysis; image tiles were treated as technical observations used to derive the animal-level metric and were not considered independent biological replicates.

### BAL albumin assay

Albumin levels in BAL fluid were quantified using the BCG Albumin Assay Kit (Sigma-Aldrich, MAK124) according to the manufacturer’s instructions.

### Hydroxyproline assay

Lung hydroxyproline content was measured as previously described [26]. Right upper lung lobes were homogenized in 600 μL PBS per lobe using an electric tissue homogenizer. Lung homogenates and cis-4-hydroxy-L-proline standards (serial dilutions from 400 to 0 μg/mL; Sigma-Aldrich) were mixed with an equal volume of 12 N HCl and hydrolyzed at 120°C for 8 hours. Citrate-acetate buffer (5% citric acid, 1.2% glacial acetic acid, 7.24% sodium acetate, 3.4% sodium hydroxide in water) and chloramine-T solution (0.141 g chloramine-T, 1 mL n-propanol, 1 mL water, 8 mL citrate-acetate buffer) were added, and samples were incubated for 20 minutes at room temperature. Ehrlich’s reagent (2.5 g 4-DMAB, 9.3 mL n-propanol, 3.9 mL 70% perchloric acid) was then added, followed by a 20-minute incubation at 65°C. Absorbance was read at 550 nm.

### OxPL lipidomics analysis

Mouse lungs were harvested, snap-frozen and shipped to University of California, Los Angeles (UCLA) for targeted lipidomics. Lipid extraction and lipidomic analysis were performed in collaboration with the laboratory of Elizabeth J. Tarling (UCLA), as described [35].

Approximately 10 mg of wet lung tissue was homogenized in 100 µL of HPLC-grade water and 300 µL of HPLC-grade 1-butanol with 30 µL of an internal standard mixture (500 ng/mL). The mixture contained 06:0 PC-d22 and 17:0/20:4 PC, which bracketed the elution range of the oxidized phosphatidylcholines analyzed. After addition of 400 µL of 10% NaCl and 300 µL of 1-butanol, samples were vortexed for 1 min and centrifuged at 2,000 rpm for 10 min. The upper organic phase was transferred to a clean glass tube and evaporated under argon. The residue was reconstituted in 150 µL of methanol and centrifuged at 14,000 rpm for 10 min to remove debris. The clarified extract was transferred to a mass spectrometry vial.

Targeted liquid chromatography–tandem mass spectrometry (LC–MS/MS) was performed using an Agilent 1290 Infinity liquid chromatograph coupled to an AB Sciex 5500 QTRAP mass spectrometer. Samples were separated on a Kinetex C8 reversed-phase column (150 × 3 mm, 2.6 µm, 100 Å) at 300 µL/min. Mobile phase A consisted of water, acetonitrile, and 2-propanol (90:5:5, v/v/v), and mobile phase B consisted of 2-propanol and acetonitrile (75:25, v/v). The gradient was held at 40% A for 30 s, decreased linearly to 0% A over 11 min, and was held at 0% A for 2 min before returning to the initial conditions. The total run time was 15 min. The injection volume was 10 µL, and the autosampler was maintained at 4 °C.

P(OV)PC and P(OB)PC were quantified in positive-ion mode using unscheduled multiple reaction monitoring. The precursor-to-product ion transitions were *m/z* 594.0/184.1 and 594.4/125.1 for P(OV)PC and *m/z* 580.4/184.1 and 580.4/125.1 for P(OB)PC. Data were processed using Analyst and MultiQuant software. The reported lower limit of quantification was 0.15 ng/mL. The upper limit of quantification was 80 ng/mL.

### E06-scFv titer ELISA

Ninety-six–well ELISA plates were coated overnight at 4°C with 40 μL of 5 μg/mL phosphocholine-BSA (PC-BSA; Biosearch Technologies, PC-1011) in PBS. Plates were blocked with 1% BSA/Tris-buffered saline (TBS) for 1 hour at room temperature and washed 3 times with TBS. Plasma (diluted 1:20) or BAL fluid (diluted 1:2) in 1% BSA/TBS was added (25 μL/well) and incubated for 90 minutes at room temperature. Bound E06-scFv was detected using anti-His tag antibody conjugated to alkaline phosphatase (Sigma-Aldrich; 1:2,000 in 1% BSA/TBS, 50 μL/well, 1 hour at room temperature). Plates were washed 3 times with TBS and once with deionized water to remove phosphate. LumiPhos 530 (50%, diluted in deionized water; Lumigen, Southfield, MI) was added (25 μL/well) and incubated for 75 minutes. Chemiluminescent signal was measured as relative light units per 100 milliseconds (RLU/100 ms) using a Synergy HTX multimode reader (BioTek, Winooski, VT).

### RNA-sequencing library preparation

Total RNA was isolated from mouse lungs by homogenization in TRIzol reagent followed by purification using the Direct-zol RNA MiniPrep Kit (Zymo Research, Irvine, CA) according to the manufacturer’s instructions. mRNA was enriched using Oligo d(T)25 magnetic beads (New England Biolabs). Poly-A–enriched mRNA was fragmented in 2X SuperScript III first-strand buffer (Thermo Fisher Scientific) with 10 nM DTT at 94°C for 9 minutes. First-strand cDNA synthesis was performed using 3 μg/μL random primer (Thermo Fisher Scientific), 50 μM oligo dT (Thermo Fisher Scientific), 0.5 μL SUPERase-In, and 10 mM dNTPs (Thermo Fisher Scientific) at 50°C for 1 minute, followed by incubation with 5.8 μL water, 1 μg/μL actinomycin D, 100 nM DTT, 1% Tween 20, and 0.5 μL SuperScript III at 25°C for 10 minutes and then 50°C for 50 minutes. Reactions were cleaned up with 36 μL RNAClean XP beads (Beckman Coulter) and eluted in 10 μL water. Second-strand synthesis with dUTP was performed using 10X Blue Buffer (Enzymatics), a dNTP mix containing dUTP (10 nM each dATP, dCTP, dGTP, and dUTP; Promega), RNase H (Enzymatics), and DNA polymerase I (Enzymatics), with incubation at 16°C for at least 1 hour. Products were purified with SpeedBeads (13% PEG 8000/2.5 M NaCl) and eluted in DNA Elution Buffer (Zymo Research). dsDNA end repair was performed using T4 DNA polymerase, Klenow fragment, and T4 polynucleotide kinase (all Enzymatics) at 20°C for 30 minutes, followed by bead cleanup. dA-tailing was performed using Klenow fragment (3′→5′ exo⁻; Enzymatics) at 37°C for 30 minutes. Y-shaped adaptors were ligated using T4 DNA ligase HC (Enzymatics) for 15 minutes at room temperature, followed by bead cleanup. Uracil-DNA glycosylase (UDG) was used to digest the second strand (30 minutes at 37°C), and libraries were amplified by PCR using NEBNext 2X High-Fidelity PCR Master Mix (New England Biolabs) for 14 cycles, followed by a final bead cleanup and elution in DNA Elution Buffer (Zymo Research).

### RNA-sequencing analysis

FASTQ files were aligned to the mm10 mouse reference genome using STAR [36]. Gene expression was quantified using HOMER. Raw gene-level counts were used for differential gene expression analysis with DESeq2 [37], with significance defined as an adjusted P value of less than 0.05 and an absolute log₂ fold change greater than 1. TPM-normalized expression values were used for visualization. Gene ontology analysis was performed using Metascape [38].

### Data availability statement

The raw sequencing data and processed gene expression data generated in this study have been deposited in the NCBI Gene Expression Omnibus (GEO) under accession number GSE354213 (https://www.ncbi.nlm.nih.gov/geo/query/acc.cgi?acc=GSE354213). The individual, animal-level values underlying every figure panel in this manuscript, including survival and body weight, lung hydroxyproline, per-field and per-animal Ashcroft scores, collagen-positive area, tile-level output of the extracellular matrix morphometric analysis, flexiVent parameters, bronchoalveolar lavage total and differential cell counts, the lipid-laden macrophage index, OxPL concentrations, and multiplex cytokine concentrations, are provided in S1 Data.

### BAL and plasma cytokine multiplex assay

Cytokine levels (IL-1β, IL-10, Ccl2, Ccl3, Cxcl2, TNF-α, TGF-β1, TGF-β2, and TGF-β3) were measured in mouse BAL fluid and plasma using the MSD multiplex assay platform (Meso Scale Discovery, Rockville, MD). Both BAL fluid and plasma samples were diluted 2-fold prior to analysis. Analytes whose measured signal fell outside the assay quantification range were excluded from quantitative analysis, and the effective *n* for each analyte is reported in the corresponding figure legend.

### Experimental design, randomization, and blinding

Sample sizes were determined by animal availability within each experimental cohort, and no formal a priori power calculations were performed. Data from independent experimental cohorts were pooled for analysis. Within each cohort, mice of each genotype were allocated to BLM or saline treatment randomly, with efforts made to maintain approximately equal numbers of BLM- and saline-treated mice within each cage to minimize potential cage-related confounding. Ashcroft scoring was performed by an investigator blinded to genotype and treatment. Differential cell counting and lipid-laden macrophage index scoring were performed by an investigator blinded to genotype and treatment. Hydroxyproline content, collagen-positive area, extracellular matrix morphometry, and flexiVent parameters were measured using automated or standardized procedures.

### Statistics

Data are presented as mean ± SEM unless otherwise indicated. The mouse was considered the biological unit for all in vivo statistical comparisons. Experiments with a crossed genotype-by-treatment design (WT and E06-Tg; saline and BLM) were analyzed by 2-way ANOVA followed by Šídák’s multiple-comparison test. Experiments spanning multiple time points were analyzed by 2-way ANOVA with genotype and time as factors, followed by Šídák’s test on prespecified between-genotype contrasts within each time point. All *P* values reported from these analyses are multiplicity-adjusted. Survival was analyzed using the log-rank (Mantel-Cox) test. Longitudinal body weight changes were analyzed using a repeated-measures mixed-effects model fitted by restricted maximum likelihood (REML), with genotype and time as fixed effects and repeated measurements within individual mice. For the ultrastructural matrix analysis, tile-level measurements were averaged at the slide/animal level before group-level statistical testing. Differences between saline-treated WT and E06-Tg mice were also assessed for each applicable endpoint to evaluate potential baseline effects of E06 transgene expression. The results of these comparisons are reported in the corresponding figure legends or supplementary statistical results. Comparisons based on fewer than 3 animals per group are presented descriptively without inferential statistics. No data points were excluded from analysis, except for cytokine multiplex measurements that fell outside the assay’s quantifiable range, which were excluded from the corresponding analyses. A *P* value <0.05 was considered statistically significant. Statistical analyses were performed using GraphPad Prism 11.0.0 (GraphPad Software, Boston, MA).

### Study approval

All animal procedures were reviewed and approved by the Institutional Animal Care and Use Committee (IACUC) of the University of California, San Diego (Protocol Number: S06072), and were performed in accordance with the Guide for the Care and Use of Laboratory Animals of the NIH. This study did not involve human participants.

## Results

### OxPL neutralization reduces BLM-induced mortality and fibrotic remodeling

E06-Tg mice, which secrete the OxPL-neutralizing E06-scFv into both plasma and the alveolar space (S1 Fig A), were protected from BLM-induced mortality. Following a single intratracheal dose of BLM, death events were recorded in 14 of 37 WT mice (37.8%) and 4 of 40 E06-Tg mice (10.0%). E06-Tg mice exhibited a significantly higher probability of survival over the 21-day observation period than WT mice (Fig 1A; adjusted P = 0.0132). E06-Tg mice also lost less body weight after BLM administration, reaching a nadir 10% below baseline compared with 18% in WT mice (Fig 1B). These findings indicate that sustained neutralization of E06-recognized OxPL reduces overall disease severity after BLM-induced lung injury.

**Fig 1.**
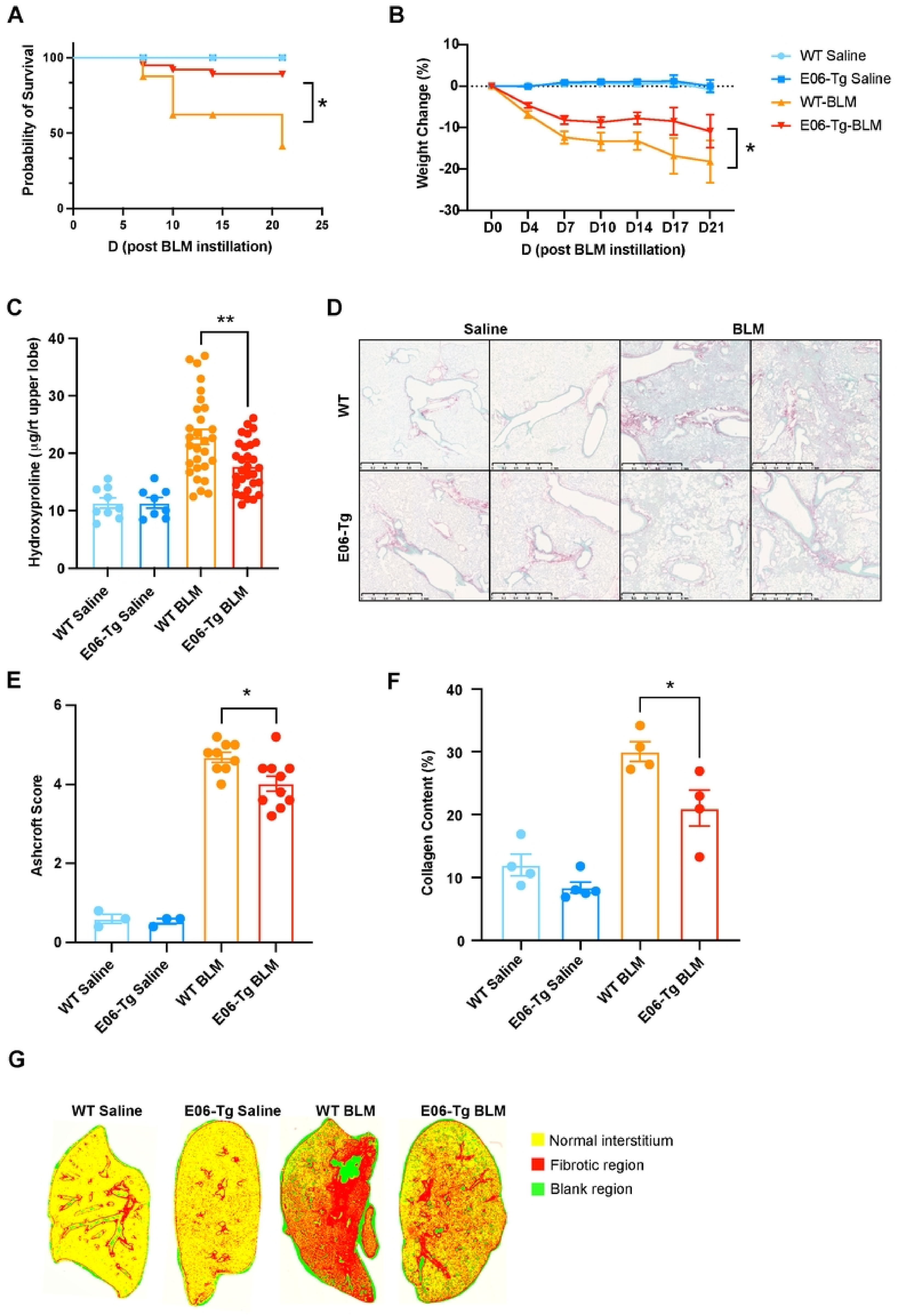
Neutralization of oxidized phospholipids reduces disease severity and fibrotic remodeling after bleomycin-induced lung injury. (A) Kaplan–Meier survival of wild-type (WT) and E06-scFv transgenic (E06-Tg) mice following intratracheal saline or BLM administration. WT saline, *n* = 26; E06-Tg saline, *n* = 23; WT BLM, *n* = 37; E06-Tg BLM, *n* = 40. Probability of survival of WT BLM and E06-Tg BLM mice was compared using a two-sided log-rank (Mantel–Cox) test followed by Holm–Šídák multiple-comparison test; adjusted *P*=0.0132. (B) Longitudinal change in body weight, expressed as percentage change from baseline on day 0. Initial group sizes were WT saline, *n* = 26; E06-Tg saline, *n* = 23; WT BLM, *n* = 37; and E06-Tg BLM, *n* = 40. WT BLM and E06-Tg BLM mice were compared using a repeated-measures mixed-effects model fitted by restricted maximum likelihood; genotype effect, *P*=0.0033. (C) Lung hydroxyproline content at day 14. WT saline, *n* = 9; E06-Tg saline, *n* = 8; WT BLM, *n* = 29; E06-Tg BLM, *n* = 30. Data were analyzed by two-way ANOVA followed by Šídák’s multiple-comparison test; WT BLM versus E06-Tg BLM, adjusted *P*=0.0051; WT saline versus E06 saline, adjusted *P*=0.9992. (D) Representative Picrosirius Red/Fast Green-stained lung sections at day 14. Images are representative of WT saline (*n* = 6), E06-Tg saline (*n* = 6), WT BLM (*n* = 9), and E06-Tg BLM (*n* = 10) mice. Scale bars, 1 mm. (E) Blinded Ashcroft fibrosis scores at day 14. Each point represents the mean score for an individual mouse. WT BLM and E06-Tg BLM groups were compared by two-way ANOVA followed by Šídák’s multiple-comparison test; adjusted *P*=0.0278. WT saline versus E06 saline, adjusted *P*=0.9809. WT saline, *n* = 3; E06-Tg saline, *n* = 3; WT BLM, *n* = 9; E06-Tg BLM, *n* = 10. (F) Quantification of collagen-positive tissue in whole-lung Picrosirius Red-stained sections using Orbit Image Analysis. WT saline, *n* = 4; E06-Tg saline, *n* = 5; WT BLM, *n* = 4; E06-Tg BLM, *n* = 4. Groups were compared by two-way ANOVA followed by Šídák’s multiple-comparison test; WT BLM versus E06-Tg BLM, adjusted *P*=0.0034. WT saline versus E06 saline, adjusted *P*=0.3418. (G) Representative Orbit classification maps corresponding to the analysis in F, showing normal interstitium and collagen-positive fibrotic regions. For all quantitative panels, individual symbols represent individual mice and data are shown as mean ± SEM unless otherwise indicated. \**P*<0.05; \*\**P*<0.01.

We next assessed fibrotic remodeling at day 14. Lung hydroxyproline content was significantly lower in BLM-treated E06-Tg mice than in WT controls (Fig 1C). Consistent with this biochemical measurement, Picrosirius Red staining demonstrated less collagen deposition in E06-Tg lungs (Fig 1D). Fibrosis severity assessed by blinded Ashcroft scoring was also significantly lower in E06-Tg mice (Fig 1E), and whole-section image analysis independently demonstrated reduced collagen-positive area (Fig 1, F and G). Absolute Ashcroft scores were low in both genotypes, consistent with the modest fibrosis produced by a single 1.5 U/kg dose of BLM at this time point, and hydroxyproline content and collagen-positive area provide the larger dynamic range for this comparison. Together, these complementary measurements indicate that neutralization of E06-recognized OxPL reduces collagen accumulation and histopathologic remodeling following BLM challenge.

### OxPL neutralization preserves lung and extracellular matrix architecture and pulmonary mechanics

Histologic examination demonstrated preservation of lung architecture in E06-Tg mice. At day 14, BLM-treated WT lungs showed prominent alveolar septal thickening, inflammatory accumulation, and loss of normal airspace architecture, whereas these changes were less pronounced in E06-Tg lungs (Fig 2A). To quantify matrix organization beyond conventional histologic scoring, we applied a previously described high-dimensional ultrastructural analysis to Picrosirius Red-stained whole-lung sections [33, 34]. The analysis quantified 147 local and global matrix features, including fiber length, diameter, branching, alignment, and tissue porosity. A similarity-based trajectory was then used to assign matrix pseudotime, with low values representing normal-like interstitial architecture and increasing values representing progressive structural disruption. Tile-level measurements were averaged at the slide level to generate an animal-level matrix pseudotime value for biological comparison. BLM-treated WT lungs showed substantially greater matrix disruption, whereas E06-Tg lungs remained closer to saline-treated controls (Fig 2, B and C).

**Fig 2.**
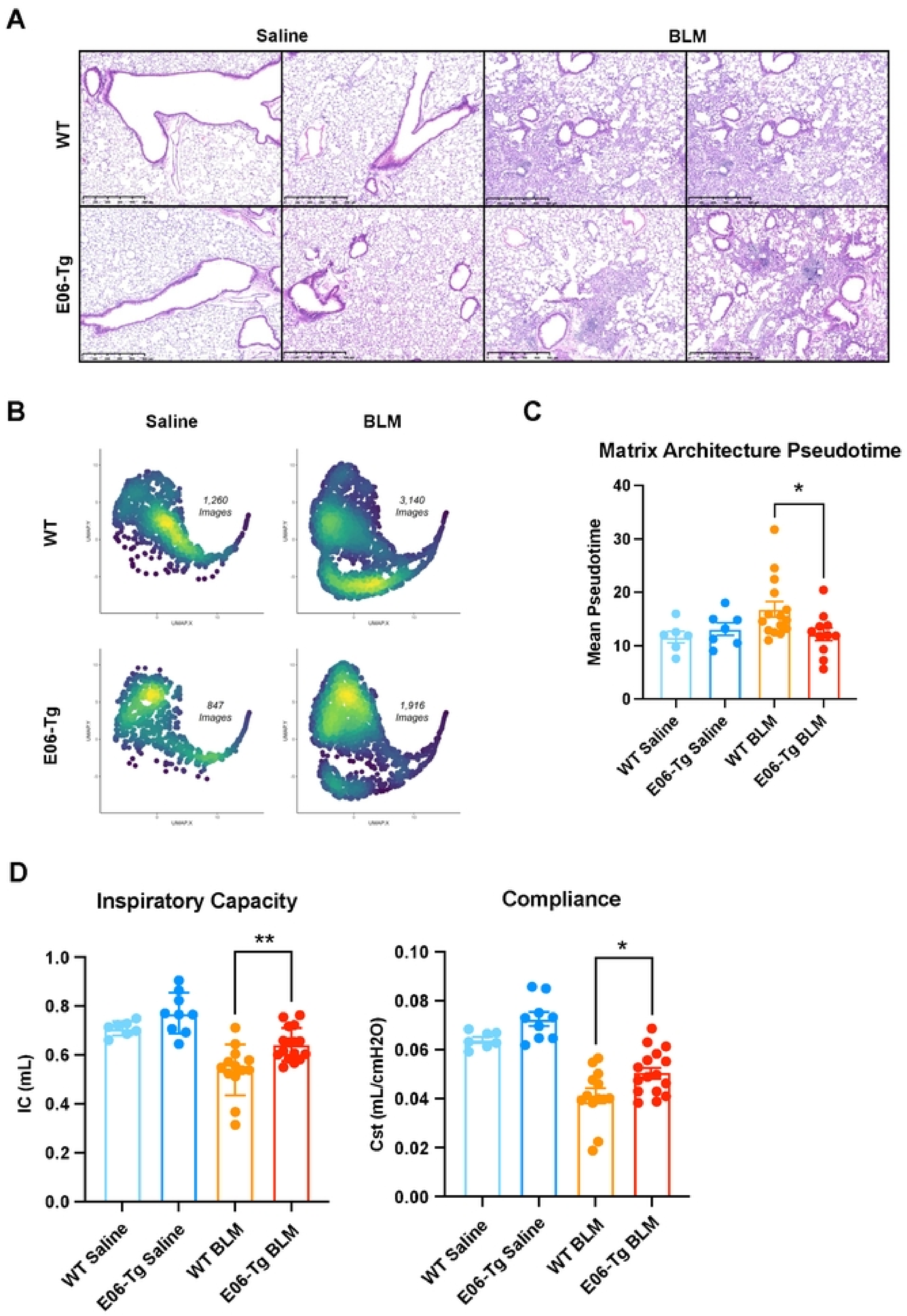
Oxidized phospholipid neutralization preserves lung architecture, extracellular matrix organization, and pulmonary mechanics after bleomycin injury. (A) Representative hematoxylin and eosin-stained lung sections from WT and E06-Tg mice 14 days after saline or BLM administration. BLM-treated WT lungs show alveolar septal thickening, inflammatory-cell accumulation, and disruption of alveolar architecture, whereas these changes are attenuated in E06-Tg lungs. Images are representative of *n* = 6 mice per group. Scale bars, 500 μm. (B) High-dimensional analysis of extracellular matrix architecture in Picrosirius Red-stained whole-lung sections. Each point represents an image tile positioned along the matrix-architecture trajectory according to 147 morphometric features and colored by inferred pseudotime. Tile-level measurements were used to characterize spatial heterogeneity within each lung and were subsequently averaged at the slide/animal level for biological comparison. (C) Animal-level matrix pseudotime at day 14. Each symbol represents one mouse and is the mean pseudotime of all image tiles analyzed from that lung section. WT saline, *n* = 6; E06-Tg saline, *n* = 7; WT BLM, *n* = 15; E06-Tg BLM, *n* = 11. A total of 7,163 image tiles were analyzed across lung sections, with 25–700 tiles per animal (median, 78.5). Groups were compared by two-way ANOVA followed by Šídák’s multiple-comparison test. WT BLM versus E06-Tg BLM, adjusted *P*=0.0471. WT saline versus E06 saline, adjusted *P*=0.9415. (D) Inspiratory capacity and static respiratory system compliance measured by flexiVent at day 14. WT saline, *n* = 7; E06-Tg saline, *n* = 9; WT BLM, *n* = 13; E06-Tg BLM, *n* = 16. Groups were compared by two-way ANOVA followed by Šídák’s multiple-comparison test; WT BLM versus E06-Tg BLM inspiratory capacity, adjusted *P*=0.0040; Compliance, adjusted *P*=0.0170. WT saline versus E06-Tg saline inspiratory capacity, adjusted *P*=0.3062; Compliance, adjusted *P*=0.1005.

We next asked whether preservation of tissue architecture was accompanied by preservation of lung function. At day 14, BLM-treated WT mice exhibited reductions in inspiratory capacity and respiratory system compliance, whereas both measures were significantly higher in E06-Tg mice (Fig 2D). Saline-treated WT and E06-Tg mice did not differ significantly in either measure (inspiratory capacity, adjusted *P* = 0.3062; respiratory compliance, adjusted *P* = 0.1005), indicating that the day-14 difference does not reflect a constitutive effect of the transgene on lung mechanics. In contrast, methacholine challenge did not identify a significant genotype-dependent difference in airway responsiveness after BLM (S2 Fig). These findings link OxPL neutralization to preservation of lung parenchymal structure and mechanics rather than to a major effect on airway responsiveness.

### OxPL neutralization limits macrophage lipid accumulation and inflammatory-cell recruitment

Because E06 binds phosphocholine-containing oxidation-specific epitopes, we asked whether E06-Tg lungs accumulated less of the oxidized phosphatidylcholine species carrying them. In an exploratory set of lungs (2 to 5 animals per group) analyzed by targeted mass spectrometry, P(OV)PC was lower in E06-Tg than in WT lungs at day 7 after BLM challenge, though not at day 14, and P(OB)PC did not differ between genotypes at either time point (S1 Fig B). Given the small sample sizes, these measurements are descriptive, and they do not distinguish reduced OxPL generation from differences in binding, clearance, or secondary production during tissue injury. These epitopes are displayed not only on oxidized lipids but also on the surface of apoptotic cells and micro-vesicles. We therefore examined lipid accumulation in BAL macrophages/monocytes after BLM injury. Oil Red O staining of BAL cytospins demonstrated fewer lipid-laden macrophages in E06-Tg mice than in WT controls at day 14 (Fig 3A). Oil Red O detects neutral lipid rather than OxPL specifically, so this observation indicates that sustained OxPL neutralization is associated with reduced macrophage lipid accumulation during BLM-induced lung injury, without establishing that the accumulated material is itself OxPL.

**Fig 3.**
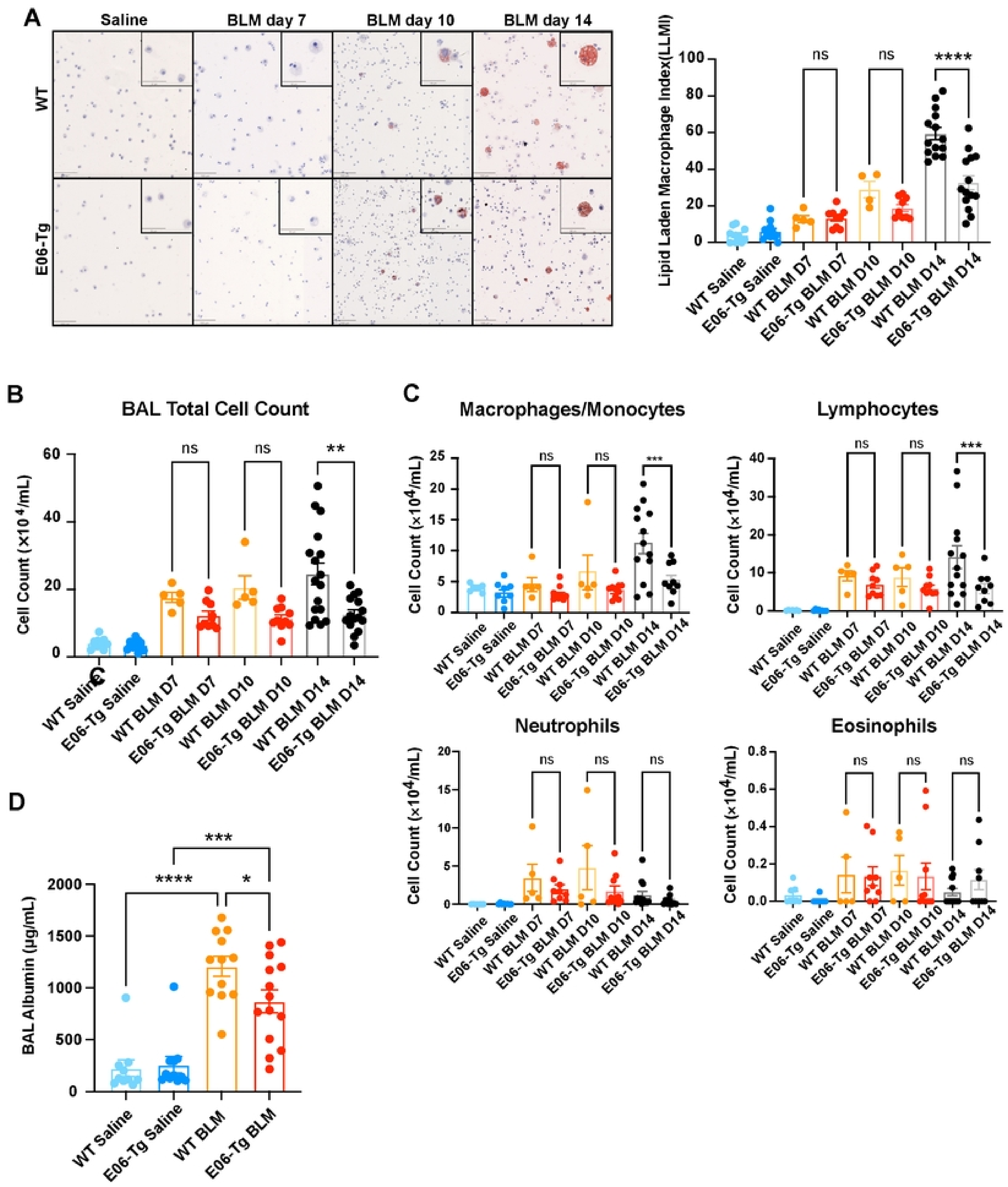
Oxidized phospholipid neutralization reduces macrophage lipid accumulation, inflammatory-cell recruitment, and alveolar-capillary barrier injury after bleomycin injury. (A) Representative Oil Red O-stained BAL cytospin preparations and quantification of the lipid-laden macrophage index (LLMI) after saline or BLM administration. Scale bars, 100 μm. Neutral lipid droplets are stained red and nuclei are counterstained blue. WT saline, *n* = 12; E06-Tg saline, *n* = 12; WT BLM day 7, *n* = 5; E06-Tg BLM day 7, *n* = 9; WT BLM day 10, *n* = 4; E06-Tg BLM day 10, *n* = 9; WT BLM day 14, *n* = 14; E06-Tg BLM day 14, *n* = 14. Groups were compared by two-way ANOVA followed by Šídák’s multiple-comparison test. WT BLM day 14 versus E06-Tg BLM day 14, adjusted *P*<0.0001 (****); ns, not significant (WT saline versus E06 saline, adjusted *P*=0.8862; WT BLM day 7 versus E06-Tg BLM day 7, adjusted *P*=0.9678; WT BLM day 10 versus E06-Tg BLM day 10, adjusted *P*=0.1085). (B) Total BAL cell numbers after saline or BLM administration at the indicated time points. WT saline, *n* = 11; E06-Tg saline, *n* = 13; WT BLM day 7, *n* = 5; E06-Tg BLM day 7, *n* = 9; WT BLM day 10, *n* = 5; E06-Tg BLM day 10, *n* = 10; WT BLM day 14, *n* = 17; and E06-Tg BLM day 14, *n* = 15. Statistical significance was assessed by two-way ANOVA followed by Šídák’s multiple-comparison test. WT BLM day 14 versus E06-Tg BLM day 14, adjusted *P*=0.0011; ns, not significant (WT saline versus E06 saline, adjusted *P*=0.9908; WT BLM day 7 versus E06-Tg BLM day 7, adjusted *P*=0.2208; WT BLM day 10 versus E06-Tg BLM day 10, adjusted *P*=0.0717). (C) BAL macrophage/monocyte, lymphocyte, neutrophil, and eosinophil numbers determined by morphological differential counting. WT saline, *n* = 7; E06-Tg saline, *n* = 8; WT BLM day 7, *n* = 5; E06-Tg BLM day 7, *n* = 9; WT BLM day 10, *n* = 5; E06-Tg BLM day 10, *n* = 10; WT BLM day 14, *n* = 13; E06-Tg BLM day 14, *n* = 9. WT BLM versus E06-Tg BLM at day 14: Macrophage/monocyte, adjusted *P*=0.0005; lymphocyte, adjusted *P*=0.0009; ns, not significant (Macrophage/monocyte, WT saline versus E06 saline, adjusted *P*=0.9886; WT BLM day 7 versus E06-Tg BLM day 7, adjusted *P*=0.7941; WT BLM day 10 versus E06-Tg BLM day 10, adjusted *P*=0.4361; Lymphocytes, WT saline versus E06 saline, adjusted *P*=0.9995; WT BLM day 7 versus E06-Tg BLM day 7, adjusted *P*=0.7746; WT BLM day 10 versus E06-Tg BLM day 10, adjusted *P*=0.7410; Neutrophils, WT saline versus E06 saline, adjusted *P*=0.9997; WT BLM day 7 versus E06-Tg BLM day 7, adjusted *P*=0.5439; WT BLM day 10 versus E06-Tg BLM day 10, adjusted *P*=0.0964; WT BLM day 14 versus E06-Tg BLM day 14, adjusted *P*=0.8193; Eosinophils, WT saline versus E06 saline, adjusted *P*=0.8861; WT BLM day 7 versus E06-Tg BLM day 7, adjusted *P*=0.9055; WT BLM day 10 versus E06-Tg BLM day 10, adjusted *P*=0.7285; WT BLM day 14 versus E06-Tg BLM day 14, adjusted *P*=0.7867). Groups were compared by two-way ANOVA followed by Šídák’s multiple-comparison test. (D) BAL albumin concentration at day 14. WT saline, *n* = 10; E06-Tg saline, *n* = 11; WT BLM, *n* = 12; E06-Tg BLM, *n* = 14. Groups were compared by two-way ANOVA followed by Šídák’s multiple-comparison test. Individual symbols represent individual mice and data are shown as mean ± SEM. WT-BLM versus E06-Tg-BLM, adjusted *P*=0.0353; WT saline versus E06 saline, adjusted *P*=0.9999; WT saline versus WT BLM, adjusted *P*<0.0001; E06-Tg saline versus E06-Tg BLM, adjusted *P*=0.0002. \**P*<0.05; \*\*\**P*<0.001; \*\*\*\**P*<0.0001.

This reduction in macrophage lipid accumulation was accompanied by diminished inflammatory-cell recruitment. BLM-treated E06-Tg mice had significantly fewer total BAL cells than WT mice at day 14 (Fig 3B), with significantly reduced numbers of macrophages/monocytes and lymphocytes (Fig 3C). BAL albumin increased after BLM treatment in both genotypes. BLM-treated E06-Tg mice exhibited significantly lower BAL albumin levels than WT mice (adjusted *P*=0.0353) (Fig 3D). Multiplex measurement of IL-1β, IL-10, CCL2, CCL3, CXCL2, TNF-α and TGF-β isoforms in BAL fluid and plasma likewise did not detect significant differences between BLM-treated WT and E06-Tg mice at any time point examined (S3 Fig). Together, these findings associate OxPL neutralization with reduced macrophage lipid accumulation and inflammatory-cell burden in the injured airspace, and attenuated alveolar-capillary barrier injury, as reflected by lower BAL albumin levels, without detectable differences in bulk airspace or circulating cytokine concentrations.

Exploratory whole-lung transcriptomic analyses at days 14 and 21 did not identify a robust genotype-dependent transcriptional program in the full day 14 cohort (S4 Fig); limited day-21 data were considered hypothesis-generating and are presented in S5 Fig in the Supporting Information.

## Discussion

The principal finding of this study is that endogenous E06-recognized OxPL are required for the full severity of BLM-induced lung injury and fibrotic remodeling. E06-Tg mice exhibited improved survival, reduced collagen accumulation, preservation of lung and extracellular matrix architecture, and improved pulmonary mechanics. These effects were accompanied by reduced lipid accumulation in airspace macrophages and diminished inflammatory-cell recruitment. These endpoints were measured in parallel rather than sequentially, so the present data do not establish the order in which they arise or whether any one of them is required for the others. Together, these findings support the concept that OxPL are not simply byproducts or biomarkers of oxidative lung injury but biologically active mediators that contribute to its propagation.

This conclusion builds on a substantial literature implicating OxPL in pulmonary pathophysiology while addressing a distinct question. Imai and colleagues identified OxPL as mediators of TLR4-dependent acute lung injury [16], and subsequent studies showed that enzymatic inactivation of inflammatory OxPL by AOAH limits macrophage inflammasome activation, cell death, and experimental acute lung injury [17]. In allergic airway disease, local E06 administration reduces inflammation and airway hyperresponsiveness [18]. E06-Tg mice are also protected from severe inflammatory responses to microbial or viral-mimetic challenge; notably, OxPL were increased in BAL from patients with severe COVID-19, and E06-scFv reduced morbidity, mortality, and pulmonary inflammation in a repetitive poly(I:C) model [19]. These studies establish OxPL as important mediators across several forms of lung injury but do not imply a single universal OxPL pathway. OxPL are chemically heterogeneous, their biological activities can differ among molecular species and concentrations, and their effects depend on cellular context and the balance among recognition, uptake, detoxification, and clearance pathways. Our findings extend this framework to BLM-induced fibrotic remodeling and show that sustained neutralization of endogenous E06-recognized OxPL is sufficient to preserve lung architecture and function.

The macrophage phenotype observed here is particularly relevant to current models of BLM fibrosis. Recruited monocytes give rise to monocyte-derived alveolar macrophages that acquire profibrotic programs and are required for full development of fibrosis [20], and single-cell studies have identified transitional profibrotic macrophage states within fibrotic niches in both mouse and human lung [21, 22]. Prior work directly links OxPL handling to this response: exogenous POVPC drives macrophage lipid accumulation and profibrotic activation through CD36 [23], CD36 deficiency modifies BLM fibrosis [24], and impaired degradation of OxPL through loss of LPLA2 increases alveolar macrophage lipid accumulation, TGF-beta, and fibrosis after BLM, whereas LPLA2 overexpression is protective [25]. Our observation that E06-Tg mice accumulate fewer lipid-laden BAL macrophages therefore fits an emerging model in which oxidized lipid handling shapes macrophage responses during fibrosis. However, the present data do not establish that macrophages are the sole or necessary cellular compartment mediating E06 protection, nor do they establish that Oil Red O-positive material itself is OxPL. A further alternative should also be considered. E06 binds phosphocholine-containing oxidation-specific epitopes wherever they are displayed, including on apoptotic cell membranes and microvesicles, and the parent E06 antibody inhibits macrophage phagocytosis of apoptotic cells [13]. Protection in E06-Tg mice could therefore reflect altered clearance of apoptotic cells rather than, or in addition to, neutralization of soluble OxPL. The present study does not distinguish these possibilities. Cell-specific approaches, together with direct measurement of efferocytosis in the injured airspace, will be required to determine how OxPL act across alveolar macrophage, interstitial macrophage, recruited monocyte, epithelial, endothelial, and mesenchymal compartments.

OxPL are well positioned to function as downstream amplifiers of tissue injury. Oxidative damage to cellular membranes generates OxPL, which can alter macrophage lipid handling and engage innate immune and cellular stress pathways; these responses can in turn increase tissue injury and oxidative stress, potentially generating additional oxidized lipids. Such a feed-forward model is compatible with the broad protection observed in E06-Tg mice without requiring OxPL to be the initiating cause of BLM toxicity. It may also explain why protection is evident across multiple dimensions of disease severity even though bulk BAL cytokine measurements (S3 Fig) and day-14 whole-lung transcriptomics did not show uniform suppression of classical inflammatory pathways. The relevant biology may occur within spatially restricted cellular niches or at time points not captured by bulk measurements.

An important strength of the study is the concordance between conventional fibrosis measurements, unbiased matrix analysis, and pulmonary physiology. The ultrastructural framework used here quantifies 147 matrix features and places tissue along a trajectory from normal-like to progressively disrupted extracellular matrix architecture [33, 34]. We previously applied this approach to neonatal hyperoxic lung injury, where animal-level matrix pseudotime distinguished injury-susceptible from protected lungs [34]. In the present study, E06-Tg lungs showed preservation of matrix organization after BLM, and this structural protection was accompanied by higher inspiratory capacity and compliance. The absence of a corresponding difference in methacholine responsiveness further suggests that the dominant functional benefit reflects preservation of the lung parenchyma rather than altered airway reactivity.

A single intratracheal dose of BLM is a well-characterized model of oxidative lung injury followed by inflammation and fibrosis, but it does not reproduce the chronic, progressive biology of human IPF [7–9, 39]. Fibrosis in this model can resolve, the animals are young, and characteristic features of human IPF such as fibroblastic foci and honeycombing are not reliably reproduced. Accordingly, our findings should be interpreted as evidence that E06-recognized OxPL contribute to BLM-induced lung injury and fibrotic remodeling, rather than as evidence of therapeutic efficacy in IPF. The marked difference in survival also introduces an additional consideration for later time points. Because mortality was substantially greater in WT than in E06-Tg mice, WT animals available for analyses at days 14 and 21 may represent a less severely affected subset of the original cohort. This survivor selection would be expected to underestimate rather than exaggerate the difference in disease severity between genotypes. Histology also showed patchy injury in both BLM-treated groups. Whole-lung RNA sequencing therefore averaged expression across regions with different degrees of injury and across cell populations whose relative abundance may have changed after BLM. To further explore this possibility, we examined correlations between body weight loss and other measures of disease severity (hydroxyproline levels, BAL cell count, LLMI). However, these analyses revealed no strong correlations between the examined disease parameters (data not shown). Nevertheless, the possibility of survivor-selection bias cannot be excluded.

Several additional limitations define the scope of the conclusions. E06 recognizes phosphocholine-containing oxidation-specific epitopes and therefore does not neutralize all classes of oxidized lipids. Sustained transgenic E06-scFv expression establishes target biology but does not determine whether pharmacological neutralization initiated after lung injury can modify established disease. The study was also not designed to resolve sex-specific effects. The lipidomic analysis was limited by small group sizes and is reported descriptively; the magnitude and duration of OxPL neutralization within the alveolar compartment therefore remain to be established, as does the relationship between circulating and airspace E06-scFv concentrations during injury. Finally, the RNA-sequencing studies are exploratory: the full day 14 cohort did not identify genes meeting the prespecified differential-expression threshold between BLM-treated WT and E06-Tg lungs, the phenotype-selected day 14 comparison was post hoc, and the day 21 analysis contained limited biological replication. These transcriptomic data are therefore presented in the Supplement and should be viewed as hypothesis generating.

In summary, sustained neutralization of E06-recognized OxPL improves survival and preserves lung structure and function after BLM challenge while reducing macrophage lipid accumulation, inflammatory-cell recruitment, and fibrotic remodeling. In the context of prior work demonstrating OxPL activity in acute, allergic, infectious, and fibrotic lung injury, these findings identify endogenous OxPL as a required contributor to the oxidative lipid-dependent amplification of BLM-induced disease. Whether pharmacological neutralization initiated after injury can modify established disease, and which OxPL species and cellular niches are involved, will be important next steps.

## Acknowledgements

The authors acknowledge the UCSD Moores Cancer Center Tissue Technology Shared Resource (TTSR) for tissue technology support, the UCSD School of Medicine Microscopy Core for microscopy imaging, and the IGM Genomics Center at the University of California, San Diego, for NovaSeq S4 sequencing. The authors thank Xuchu Que for assistance with E06 titer measurement; Fenghua Zeng for assistance with cytospin preparation; Xiafang Chen for assistance with mouse tissue harvesting; Charles Richard John Lalith for assistance with RNA isolation; Cadence Seymour for assistance with scanning H&E-stained cytospin slides; Elizabeth Redente for providing the hydroxyproline assay protocol and assisting with pilot experiments; Yohei Korogi and Rongbo Li for guidance in establishing the bleomycin-induced pulmonary fibrosis model; Yury Miller for valuable scientific discussions and guidance during the development of this study; Nicolaus Nazarenkov for guidance on immunofluorescence image quantification; and Payam Saisan for assistance with bioinformatic analysis.

## Author contributions

Conceptualization: Joseph L. Witztum, Xiaoli Sun, Wenxi Tang, Eniko Sajti

Data curation: Wenxi Tang, Bingpeng Yao, Ruijie Feng, Moyu Lyu, Brendan Lee

Formal analysis: Wenxi Tang, Jason L. Guo, Bingpeng Yao, Elizabeth J. Tarling

Funding acquisition: Joseph L. Witztum, Eniko Sajti, Wenxi Tang

Investigation: Wenxi Tang, Bingpeng Yao, Ruijie Feng, Moyu Lyu, Brendan Lee, Jason L. Guo, Elizabeth J. Tarling, Srinivasa T. Reddy, Dawoud Sulaiman, Arnab Chattopadhyay

Methodology: Wenxi Tang, Jason L. Guo, Xiaoli Sun, Elizabeth J. Tarling, Eniko Sajti

Project administration: Wenxi Tang, Christopher K. Glass, Joseph L. Witztum, Eniko Sajti

Resources: Joseph L. Witztum, Michael T. Longaker, Xin Sun, Christopher K. Glass, Eniko Sajti

Software: Jason L. Guo, Christopher K. Glass

Supervision: Joseph L. Witztum, Eniko Sajti

Validation: Wenxi Tang

Visualization: Wenxi Tang, Jason L. Guo

Writing - original draft: Wenxi Tang

Writing - review and editing: Wenxi Tang, Eniko Sajti

## Funding

This work was supported by the National Heart, Lung, and Blood Institute (NHLBI) of the National Institutes of Health (NIH) through grants P01HL147835 to JLW, R01HL170183 to ES, and R01HL174008 to EJT. WT was supported by an American Heart Association (AHA) Predoctoral Fellowship (23PRE1025458), and EJT received additional support from the AHA through award 23EIA1037961. CKG acknowledges support from the Ben and Wanda Hildyard Chair for Hereditary Diseases at the University of California San Diego.

The funders had no role in study design, data collection and analysis, decision to publish, or preparation of the manuscript.

## Competing interests

The authors have declared that no competing interests exist.

## Supporting Information

S1 Text. Supplemental Results and supplemental analyses

S1 Data. Underlying numerical data for the main and supporting figures.

---

**Fig S1A.**
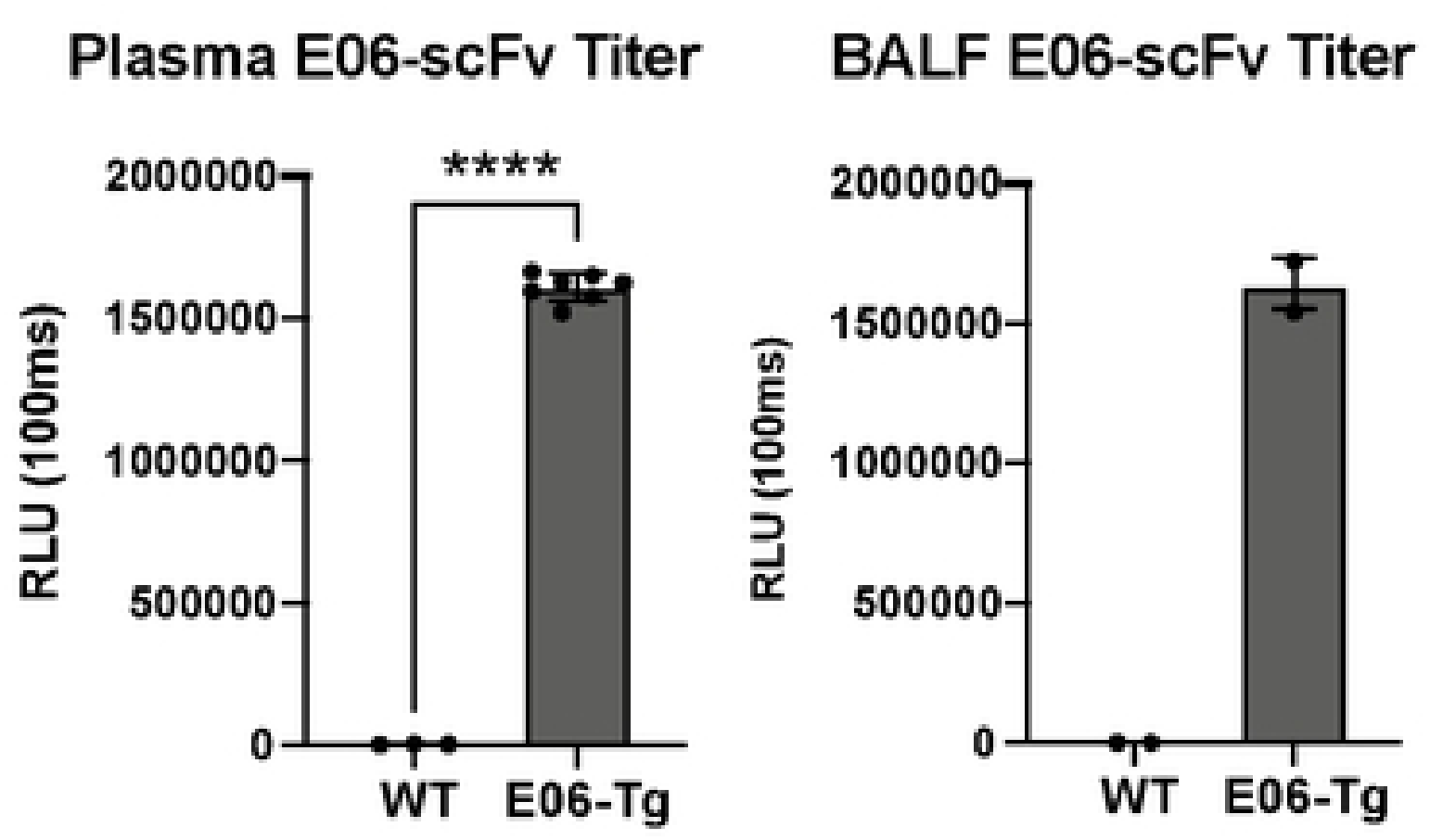

**Fig S1B.**
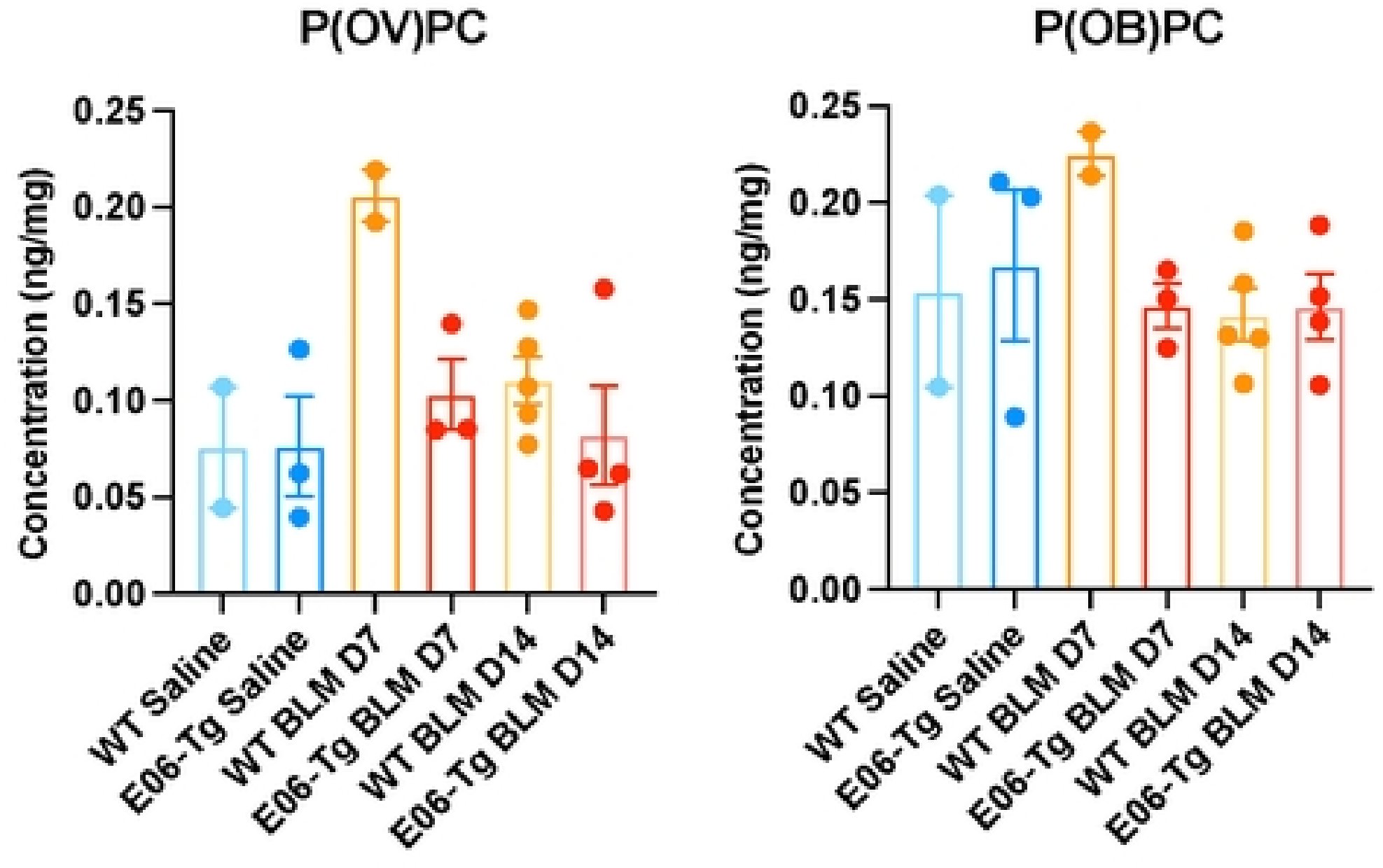

**Fig S2.**
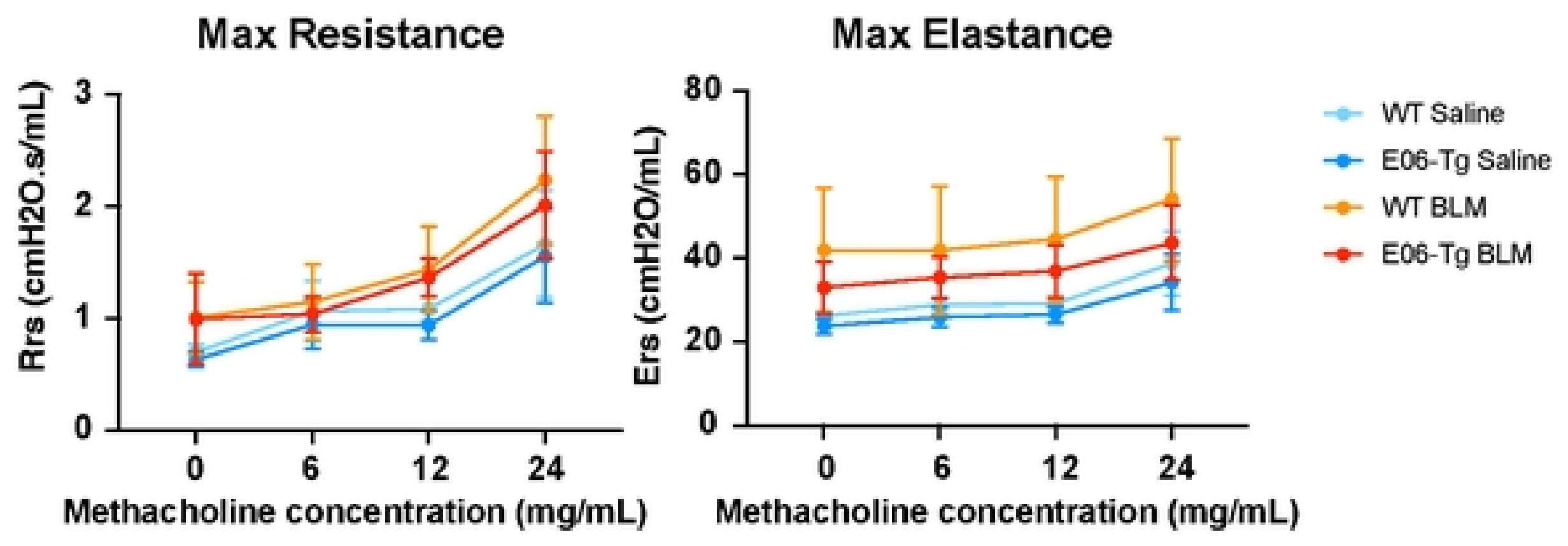

**Fig S3.**
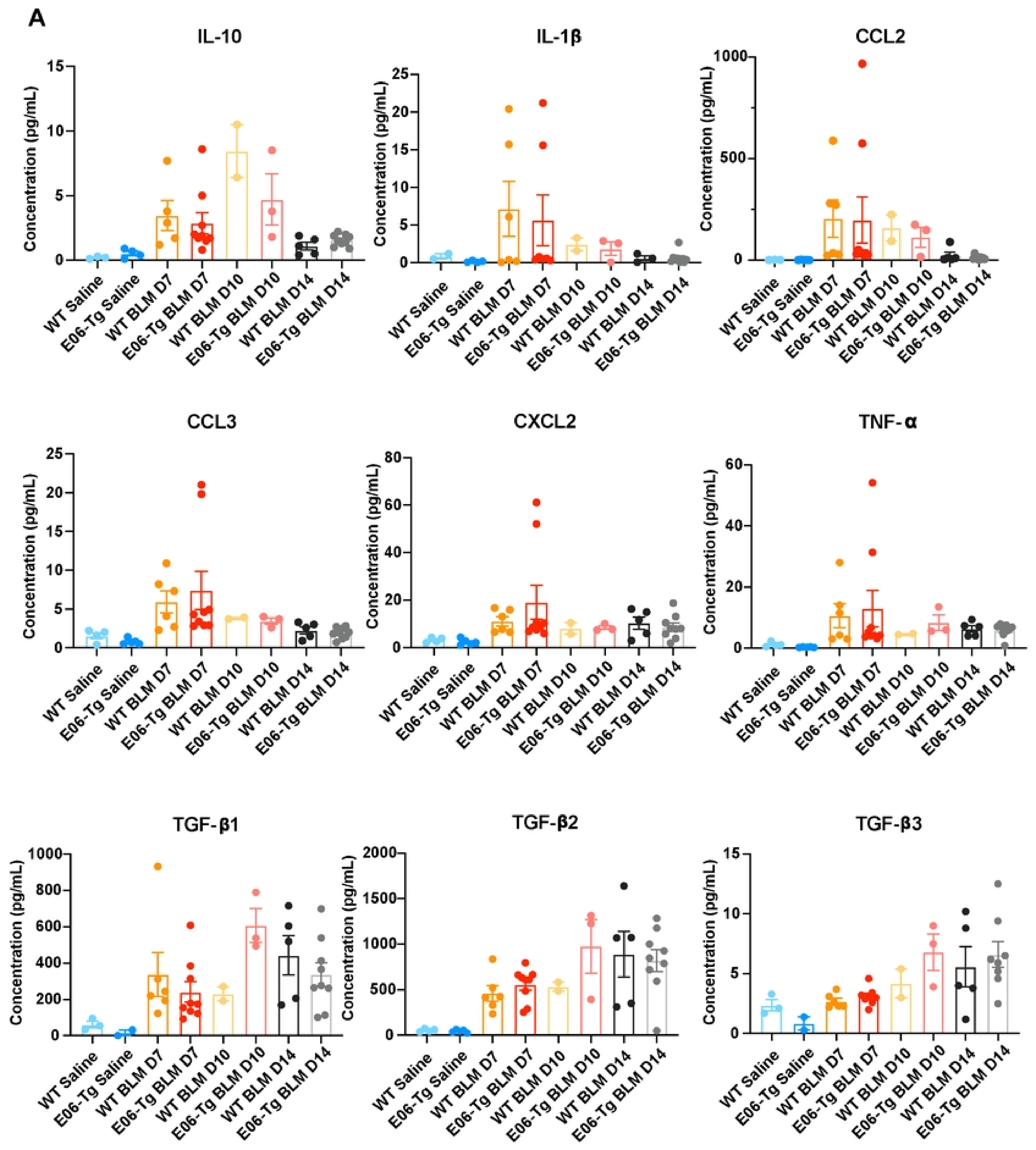
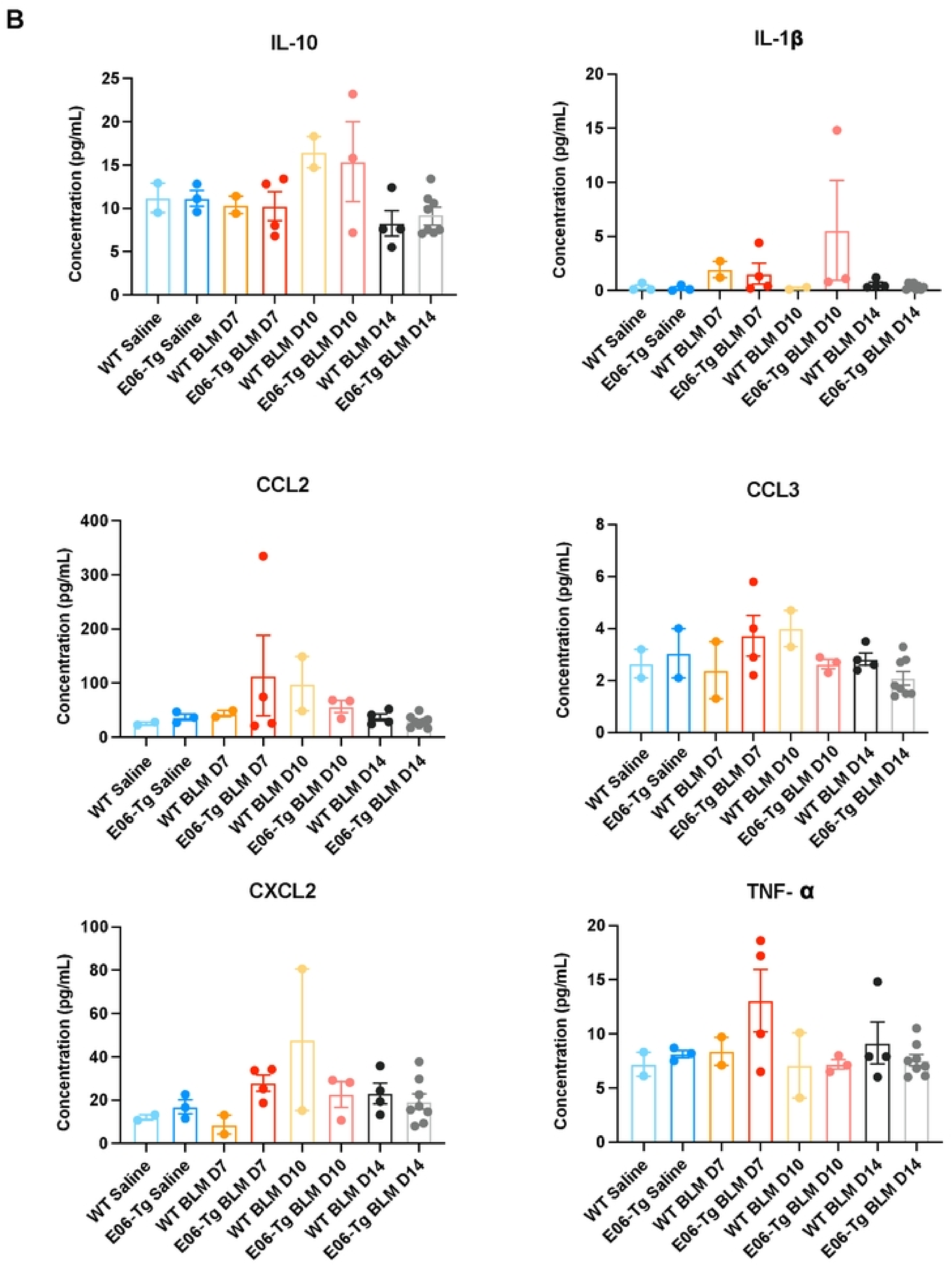

**Fig S4.**
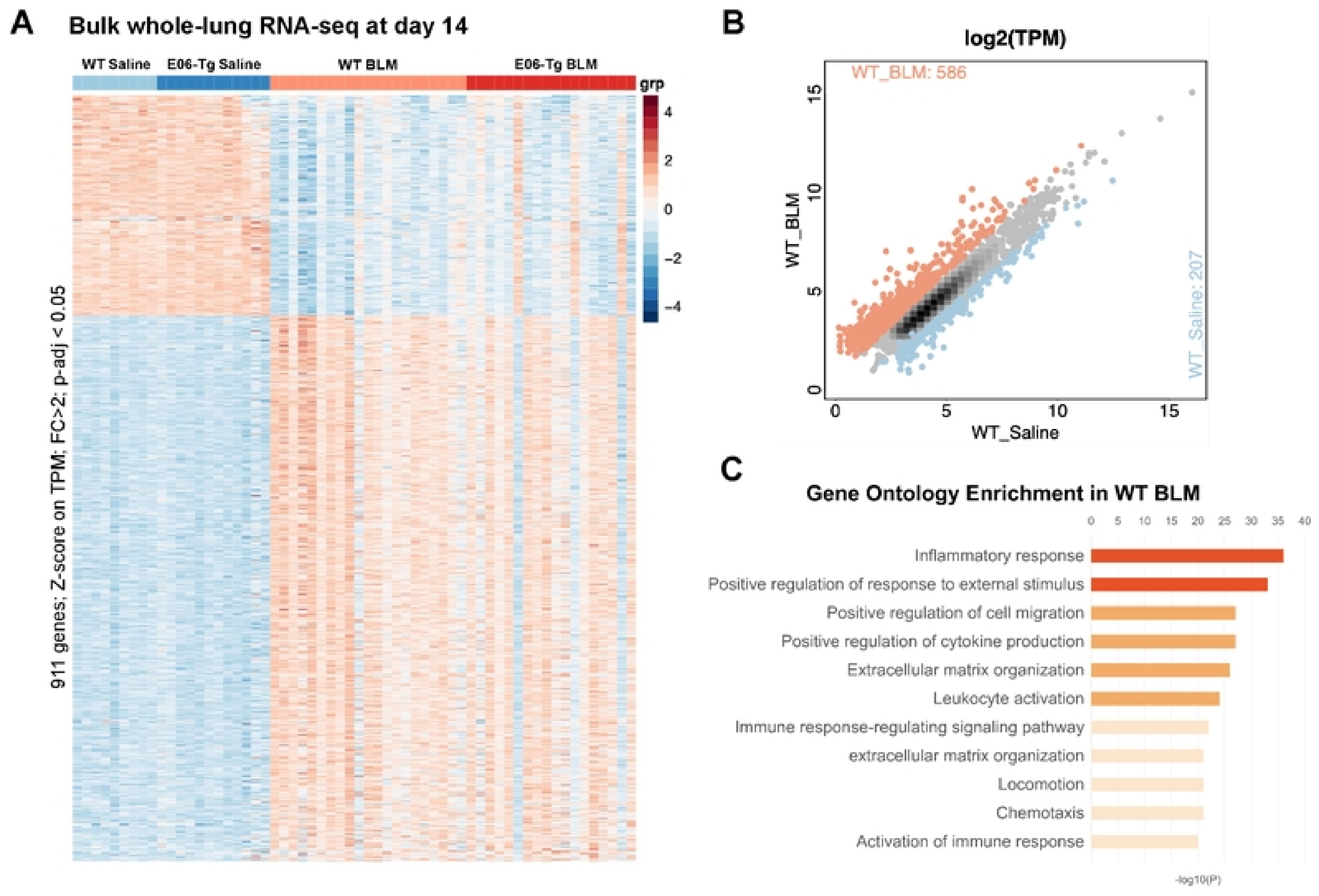

**Fig S5.**
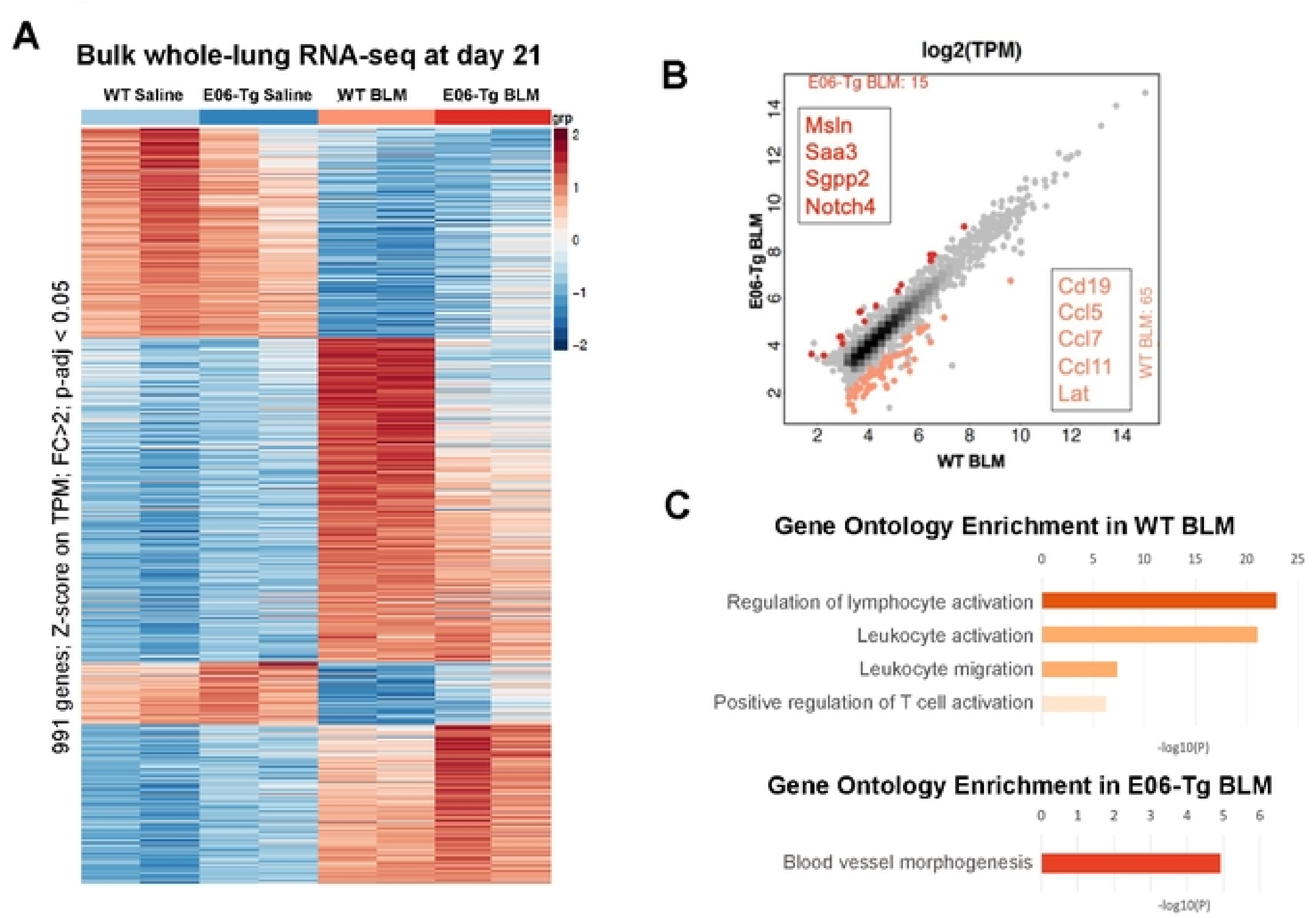

## Notes

### Competing Interest Statement

The authors have declared no competing interest.

## References

1. Wilson MS, Wynn TA. Pulmonary fibrosis: pathogenesis, etiology and regulation. Mucosal Immunol. 2009;2(2):103–21. doi: 10.1038/mi.2008.85.

2. King TE, Pardo A, Selman M. Idiopathic pulmonary fibrosis. Lancet. 2011;378(9807):1949–61. doi: 10.1016/S0140-6736(11)60052-4.

3. Kolahian S, Fernandez IE, Eickelberg O, Hartl D. Immune Mechanisms in Pulmonary Fibrosis. Am J Respir Cell Mol Biol. 2016;55(3):309–22. doi: 10.1165/rcmb.2016-0121TR.

4. Martinez FJ, Collard HR, Pardo A, Raghu G, Richeldi L, Selman M, et al. Idiopathic pulmonary fibrosis. Nat Rev Dis Primers. 2017;3(1). doi: 10.1038/nrdp.2017.74.

5. Cheresh P, Kim SJ, Tulasiram S, Kamp DW. Oxidative stress and pulmonary fibrosis. Biochim Biophys Acta. 2013;1832(7):1028–40. doi: 10.1016/j.bbadis.2012.11.021.

6. Rahman I, Skwarska E, Henry M, Davis M, O’Connor CM, FitzGerald MX, et al. Systemic and pulmonary oxidative stress in idiopathic pulmonary fibrosis. Free Radic Biol Med. 1999;27(1-2):60–8. doi: 10.1016/S0891-5849(99)00035-0.

7. Moeller A, Ask K, Warburton D, Gauldie J, Kolb M. The bleomycin animal model: A useful tool to investigate treatment options for idiopathic pulmonary fibrosis? Int J Biochem Cell Biol. 2008;40(3):362–82. doi: 10.1016/j.biocel.2007.08.011.

8. Della Latta V, Cecchettini A, Del Ry S, Morales MA. Bleomycin in the setting of lung fibrosis induction: From biological mechanisms to counteractions. Pharmacol Res. 2015;97:122–30. doi: 10.1016/j.phrs.2015.04.012.

9. Liu T, De Los Santos FG, Phan SH. The Bleomycin Model of Pulmonary Fibrosis. In: Rittié L, editor. Fibrosis: Methods and Protocols. New York, NY: Springer New York; 2017. p. 27–42.

10. Montuschi P, Toni GC, Paredi P, Pantelidis P, du Bois RM, Kharitonov SA, et al. 8-Isoprostane as a Biomarker of Oxidative Stress in Interstitial Lung Diseases. Am J Respir Crit Care Med. 1998;158(5):1524–7. doi: 10.1164/ajrccm.158.5.9803102.

11. Malli F, Bardaka F, Tsilioni I, Karetsi E, Gourgoulianis KI, Daniil Z. 8-Isoprostane levels in serum and bronchoalveolar lavage in idiopathic pulmonary fibrosis and sarcoidosis. Food Chem Toxicol. 2013;61:160–3. doi: 10.1016/j.fct.2013.05.016.

12. Lee S, Birukov KG, Romanoski CE, Springstead JR, Lusis AJ, Berliner JA. Role of Phospholipid Oxidation Products in Atherosclerosis. Circ Res. 2012;111(6):778–99. doi: 10.1161/CIRCRESAHA.111.256859.

13. Chang M-K, Bergmark C, Laurila A, Hörkkö S, Han K-H, Friedman P, et al. Monoclonal antibodies against oxidized low-density lipoprotein bind to apoptotic cells and inhibit their phagocytosis by elicited macrophages: Evidence that oxidation-specific epitopes mediate macrophage recognition. Proc Natl Acad Sci USA. 1999;96(11):6353–8. doi: 10.1073/pnas.96.11.6353.

14. Que X, Hung M-Y, Yeang C, Gonen A, Prohaska TA, Sun X, et al. Oxidized phospholipids are proinflammatory and proatherogenic in hypercholesterolaemic mice. Nature. 2018;558(7709):301–6. doi: 10.1038/s41586-018-0198-8.

15. van Dijk RA, Kolodgie F, Ravandi A, Leibundgut G, Hu PP, Prasad A, et al. Differential expression of oxidation-specific epitopes and apolipoprotein(a) in progressing and ruptured human coronary and carotid atherosclerotic lesions. J Lipid Res. 2012;53(12):2773–90. doi: 10.1194/jlr.P030890.

16. Imai Y, Kuba K, Neely GG, Yaghubian-Malhami R, Perkmann T, van Loo G, et al. Identification of Oxidative Stress and Toll-like Receptor 4 Signaling as a Key Pathway of Acute Lung Injury. Cell. 2008;133(2):235–49. doi: 10.1016/j.cell.2008.02.043.

17. Zou B, Goodwin M, Saleem D, Jiang W, Tang J, Chu Y, et al. A highly conserved host lipase deacylates oxidized phospholipids and ameliorates acute lung injury in mice. eLife. 2021;10. doi: 10.7554/eLife.70938.

18. Vaghasiya J, Jha A, Basu S, Bagan A, Jengsuksavat SK, Ravandi A, et al. Neutralizing oxidized phosphatidylcholine reduces airway inflammation and hyperreactivity in a murine model of allergic asthma. Biology (Basel). 2024;13(8). doi: 10.3390/biology13080627.

19. Di Gioia M, Poli V, Tan PJ, Spreafico R, Chu A, Cuenca AG, et al. Epigenetic silencing of interleukin-10 by host-derived oxidized phospholipids supports a lethal inflammatory response to infections. Immunity. 2025;58(9):2190–207. doi: 10.1016/j.immuni.2025.06.017.

20. Misharin AV, Morales-Nebreda L, Reyfman PA, Cuda CM, Walter JM, McQuattie-Pimentel AC, et al. Monocyte-derived alveolar macrophages drive lung fibrosis and persist in the lung over the life span. J Exp Med. 2017;214(8):2387–404. doi: 10.1084/jem.20162152.

21. Aran D, Looney AP, Liu L, Wu E, Fong V, Hsu A, et al. Reference-based analysis of lung single-cell sequencing reveals a transitional profibrotic macrophage. Nat Immunol. 2019;20(2):163–72. doi: 10.1038/s41590-018-0276-y.

22. Reyfman PA, Walter JM, Joshi N, Anekalla KR, McQuattie-Pimentel AC, Chiu S, et al. Single-Cell Transcriptomic Analysis of Human Lung Provides Insights into the Pathobiology of Pulmonary Fibrosis. Am J Respir Crit Care Med. 2019;199(12):1517–36. doi: 10.1164/rccm.201712-2410OC.

23. Kwak D, Bradley PB, Subbotina N, Ling S, Teitz-Tennenbaum S, Osterholzer JJ, et al. CD36/Lyn kinase interactions within macrophages promotes pulmonary fibrosis in response to oxidized phospholipid. Respir Res. 2023;24(1). doi: 10.1186/s12931-023-02629-6.

24. Parks BW, Black LL, Zimmerman KA, Metz AE, Steele C, Murphy-Ullrich JE, et al. CD36, but not G2A, modulates efferocytosis, inflammation, and fibrosis following bleomycin-induced lung injury. J Lipid Res. 2013;54(4):1114–23. doi: 10.1194/jlr.m035352.

25. Kwak D, Ling S, Subbotina N, Shayman JA, Sisson TH, Kim KK. Degradation of oxidized phospholipids by lysosomal phospholipase A2 regulates pulmonary fibrosis. Am J Physiol Lung Cell Mol Physiol. 2025;329(2):L214–L23. doi: 10.1152/ajplung.00038.2025.

26. Redente EF, Jacobsen KM, Solomon JJ, Lara AR, Faubel S, Keith RC, et al. Age and sex dimorphisms contribute to the severity of bleomycin-induced lung injury and fibrosis. Am J Physiol Lung Cell Mol Physiol. 2011;301(4):L510–L8. doi: 10.1152/ajplung.00122.2011.

27. Voltz JW, Card JW, Carey MA, DeGraff LM, Ferguson CD, Flake GP, et al. Male Sex Hormones Exacerbate Lung Function Impairment after Bleomycin-Induced Pulmonary Fibrosis. Am J Respir Cell Mol Biol. 2008;39(1):45–52. doi: 10.1165/rcmb.2007-0340OC.

28. Sun X, Seidman JS, Zhao P, Troutman TD, Spann NJ, Que X, et al. Neutralization of Oxidized Phospholipids Ameliorates Non-alcoholic Steatohepatitis. Cell Metab. 2020;31(1):189–206. doi: 10.1016/j.cmet.2019.10.014.

29. Bankhead P, Loughrey MB, Fernández JA, Dombrowski Y, McArt DG, Dunne PD, et al. QuPath: Open source software for digital pathology image analysis. Sci Rep. 2017;7(1). doi: 10.1038/s41598-017-17204-5.

30. Stritt M, Stalder AK, Vezzali E. Orbit Image Analysis: An open-source whole slide image analysis tool. PLoS Comput Biol. 2020;16(2). doi: 10.1371/journal.pcbi.1007313.

31. Ashcroft T, Simpson JM, Timbrell V. Simple method of estimating severity of pulmonary fibrosis on a numerical scale. J Clin Pathol. 1988;41(4):467–70. doi: 10.1136/jcp.41.4.467.

32. Gibeon D, Zhu J, Sogbesan A, Banya W, Rossios C, Saito J, et al. Lipid-laden bronchoalveolar macrophages in asthma and chronic cough. Respir Med. 2014;108(1):71–7. doi: 10.1016/j.rmed.2013.10.005.

33. Guo JL, Griffin M, Yoon J-K, Lopez DM, Zhu Y, Lu JM, et al. Histological signatures map anti-fibrotic factors in mouse and human lungs. Nature. 2025;641(8064):993–1004. doi: 10.1038/s41586-025-08727-3.

34. Abe Y, Spann NJ, Tang W, Zeng F, Seymour C, Jansky S, et al. Genetic variation in the activity of a TREM2-p53 signaling axis determines oxygen-induced lung injury. Nat Immunol. 2025;26(8):1287–98. doi: 10.1038/s41590-025-02217-4.

35. Lee E, Williams KJ, McCarthy C, Bridges JP, Redente EF, de Aguiar Vallim TQ, et al. Alveolar macrophage lipid burden correlates with clinical improvement in patients with pulmonary alveolar proteinosis. J Lipid Res. 2024;65(2). doi: 10.1016/j.jlr.2024.100496.

36. Dobin A, Davis CA, Schlesinger F, Drenkow J, Zaleski C, Jha S, et al. STAR: ultrafast universal RNA-seq aligner. Bioinformatics. 2013;29(1):15–21. doi: 10.1093/bioinformatics/bts635.

37. Love MI, Huber W, Anders S. Moderated estimation of fold change and dispersion for RNA-seq data with DESeq2. Genome Biol. 2014;15(12). doi: 10.1186/s13059-014-0550-8.

38. Zhou Y, Zhou B, Pache L, Chang M, Khodabakhshi AH, Tanaseichuk O, et al. Metascape provides a biologist-oriented resource for the analysis of systems-level datasets. Nat Commun. 2019;10(1):1523. Epub 20190403. doi: 10.1038/s41467-019-09234-6. PubMed PMID: 30944313; PubMed Central PMCID: PMCPMC6447622.

39. Jenkins RG, Moore BB, Chambers RC, Eickelberg O, Königshoff M, Kolb M, et al. An Official American Thoracic Society Workshop Report: Use of Animal Models for the Preclinical Assessment of Potential Therapies for Pulmonary Fibrosis. Am J Respir Cell Mol Biol. 2017;56(5):667–79. doi: 10.1165/rcmb.2017-0096ST.

